# Anti-PD-L1 restores blast- and infection-induced immune paralysis in mice with acute myeloid leukemia and mold pneumonia

**DOI:** 10.64898/2026.12.15.774353

**Authors:** Sebastian Wurster, Jezreel Pantaleon Garcia, Nathaniel D. Albert, Lauren Matula, Lubna Rehman, Moses M. Kasembeli, Uddalak Bharadwaj, David P. Pollock, Jeffrey J. Tarrand, Scott E. Evans, Dimitrios P. Kontoyiannis

## Abstract

Invasive pulmonary aspergillosis (IPA) and mucormycosis are severe opportunistic mold infections that frequently affect patients with hematologic malignancies, especially those with acute myeloid leukemia (AML). Conventional mold pneumonia models in pharmacologically immunosuppressed but otherwise healthy mice cannot fully recapitulate the complex immunopathology of AML. Therefore, we adapted a syngeneic cell line (C1498)-based AML model in C57BL/6 mice, established robust infection with *Aspergillus fumigatus* and *Rhizopus arrhizus* after AML induction and high-dose cytarabine chemotherapy, and validated responsiveness to frontline azole therapy. Focusing on *A. fumigatus* infection, we then studied both infection- and AML-induced changes to pulmonary immunity. nCounter-based transcriptomics and cytokine/chemokine quantification in lung tissue revealed a rapid shift from early inflammation to a paralytic immune state within 5 days of IPA infection. Compared to cytarabine-induced immunosuppression alone, underlying AML was associated with significantly attenuated neutrophil and mononuclear cell signaling following IPA infection, highlighting a profoundly suppressive effect of “blastemia” on antifungal immunity. Immunostimulatory therapy with sub-oncologic dosing of anti-PD-L1 significantly improved morbidity and mortality after IPA infection, restored T-cell functionality, and promoted pulmonary accumulation of neutrophils and macrophages. These findings indicate responsiveness to antifungal immunotherapy even in a severely immunosuppressed host environment with active AML, “blastemia”, and chemotherapy-induced neutropenia. In the future, our model will provide a unique platform to characterize the immunobiology of mold pneumonias in a background of active leukemia, study multimodal infection management in a translationally relevant setting, and evaluate the impact of new molecularly targeted anti-leukemia therapies on antifungal immunity.

## Introduction

Patients with hematological malignancies (HM), especially those with acute myeloid leukemia (AML), are at high risk for severe opportunistic mold infections (IMIs), including invasive pulmonary aspergillosis (IPA) and mucormycosis (IPM) (1,2). Because conventional antifungal therapy appears to have approached an efficacy ceiling in the setting of profound immune dysfunction associated with HM (3), adjunctive host-targeted therapies such as cytokines, hematopoietic growth factors, and immune checkpoint inhibitors (ICIs) are increasingly studied (4–8). Both antifungal drug discovery and advancement of host-targeted therapies will require pathophysiologically representative IMI infection models for translational research and preclinical validation (8).

Prolonged neutropenia during remission-induction or consolidation therapy is considered the preeminent risk factor for IMI occurrence and poor outcome in leukemia patients (2,3,9,10) and is reflected by widely used infection models in pharmacologically immunosuppressed but otherwise healthy mice (11). However, these models provide an incomplete representation of the complex immune environment encountered in real-life patients, where functional immune defects caused by the underlying malignancy often aggravate the impact of cytopenia (12–14). Of note, our clinical data in patients with acute leukemia and IPA identified significant peripheral-blood (PB) leukemic blast burden (“blastemia”) as an independent predictor of poor response to antifungal therapy and early excess mortality (14). *In-vitro* data further demonstrated that blasts from patients with AML or myelodysplastic syndrome interfere with clearance of *Aspergillus fumigatus* by mononuclear phagocytes, at least partially due to soluble mediators (14).

To capture the interrelated immune deficits caused by active leukemia, blastemia, and antileukemia chemotherapy, we herein adapt and validate a simple, cell line-driven AML model for mold pneumonia studies. We then characterize immune dynamics after IPA infection in our new AML model and compare them to non-leukemic mice with pharmacological immunosuppression, revealing convergence of leukemia- and infection-induced immune dysregulation. Lastly, we corroborate the benefit of antifungal ICI immunotherapy in our new model and study its impact on pulmonary immune defense in a background of active AML.

## Materials & Methods

### In-vivo model

Eight-week-old female C57BL/6 mice were inoculated intravenously with 1×10^6^ C1498 cells to induce AML. Cytotoxic chemotherapy with high-dose cytarabine (araC; Meitheal Pharmaceuticals) was given intraperitoneally (i. p.) on days 6-7 and 13-14 after AML induction (3×100 mg/kg/cycle in 12-hour intervals). As an alternative, less cytoreductive chemotherapy regimen, 5-azacytidine (Meitheal Pharmaceuticals) was given on days 5-9 (5 mg/kg once daily; i. p.). In one experiment, a control group without AML received our previously established cyclophosphamide (CPM; Sandoz Pharmaceuticals; i. p.) immunosuppression regimen (7), as detailed in **Supplementary Methods**.

On day 10, mice were infected by intranasal inoculation with 5×10^4^ *A. fumigatus* conidia (reference isolate AF-293, American Type Culture Collection) or 5×10^4^ *Rhizopus arrhizus* spores (clinical isolate RA-749 from MD Anderson Cancer Center), respectively. Some groups received antifungal therapy with voriconazole (Pfizer Pharmaceuticals; 20 mg/kg/day by oral gavage) for IPA or isavuconazonium sulfate (Astellas; 64 mg/kg twice daily by oral gavage) for IPM on days 13-17. Alternatively, mice received immunotherapy with anti-PD-L1 (Leinco Technologies, P371) or the corresponding non-targeting IgG2b isotype antibody (Leinco Technologies, I-1034) on days 13+15 (250 μg/kg per dose; i. p.). Infection severity was scored using the modified murine sepsis score (MSS), as described previously (7,15).

All procedures have been reviewed and approved by MD Anderson’s Institutional Animal Care and Use Committee (protocol numbers 00002249-RN00 & RN01 and 00002573-RN00).

### Hematology

After euthanasia, whole blood was collected by cardiac puncture into potassium ethylenediaminetetraacetic acid-anticoagulated blood collection tubes (Microtainer, BD). Complete blood counts were analyzed using a Sysmex XN-1000V device. Wright-Giemsa-stained blood smears (Three-Step Stain Set, Epredia) were digitalized using a BZ-X1000 microscope (Keyence) in brightfield mode with a 20× dry objective and assessed by a pathologist (J.J.T.) to determine leukemic blast burden among blood leukocytes.

### Multiplexed cytokine assay

Lung tissue was homogenized by bead beating according to our published protocol (16). Cytokine and chemokine concentrations were quantified using a 22-plex magnetic Luminex panel (R&D Systems) and a Luminex 200 reader (Luminex Corporation).

### Gene expression analyses

Lung tissue was cryopreserved in 1 mL RNAprotect Tissue Reagent (Qiagen). Tissue homogenization, RNA isolation, and quality control were performed according to our published protocols (7, 17). Gene expression was assessed using nCounter Mm Immune Exhaustion kits (Bruker Spatial Biology). Data was analyzed with nSolver v4.0 (Bruker Spatial Biology), nCounter Advanced Analysis v2.0134 (Bruker Spatial Biology), and Ingenuity Pathway Analysis (Qiagen) (18) following our published workflows (7,17). Genes with absolute inter-group fold changes >1.5 and p-values <0.05 were considered significantly differentially expressed. Significantly different canonical pathway activation was assumed at Benjamini-Hochberg adjusted p-values <0.05 and absolute z-scores ≥1.

### Flow cytometry

Murine lung tissue was processed into single-cell suspensions following published protocols (7,17,19). Briefly, lungs were mechanically dissociated, enzymatically digested (1 mg/mL collagenase IV and 50 µg/mL DNase I; 30 min, 37°C), and filtered (70 µm). Erythrocytes were lysed with ammonium-chloride-potassium buffer (Gibco). Non-specific Fc-receptor-mediated antibody binding on myeloid cells was blocked with anti-CD16/32 (clone 93; BioLegend) and True-Stain Monocyte Blocker (BioLegend) (20). Cells were stained with a 13-color spectral antibody panel (**Table S1**) and Ghost Dye UV450 (Tonbo Biosciences), fixed with 1% paraformaldehyde, and acquired on a 5-laser Cytek Aurora spectral flow cytometer with spectral unmixing in SpectroFlo (Cytek Biosciences). Data were analyzed in FlowJo v10.8.1 (FlowJo, LLC) using the gating hierarchy shown in **Figure S1**.

### Statistical analysis

R v4.3.1, Rstudio v.2023.9.0.463, Excel 365 (Microsoft Corporation), and Prism v10 (GraphPad Software) were used for data compilation, analysis, and visualization. Numbers of mice/replicates and significance tests are specified in the figure legends.

## Results

### Validation of an AML mouse model with anti-leukemia chemotherapy

To adapt a simple, cost-effective, syngeneic cell-line-based AML model, eight-week-old C57BL/6 mice were inoculated intravenously with 1×10^6^ C1498 AML blasts. Untreated (and uninfected) mice developed rapidly progressive leukemia, with a median survival time of 17 days and 20-day survival rate of 8% (**Fig. 1A**). Mice surviving until day 20 had developed significant PB blast burden (mean, 44% of blood leukocytes, **Fig. 1B**).

**Figure 1.**
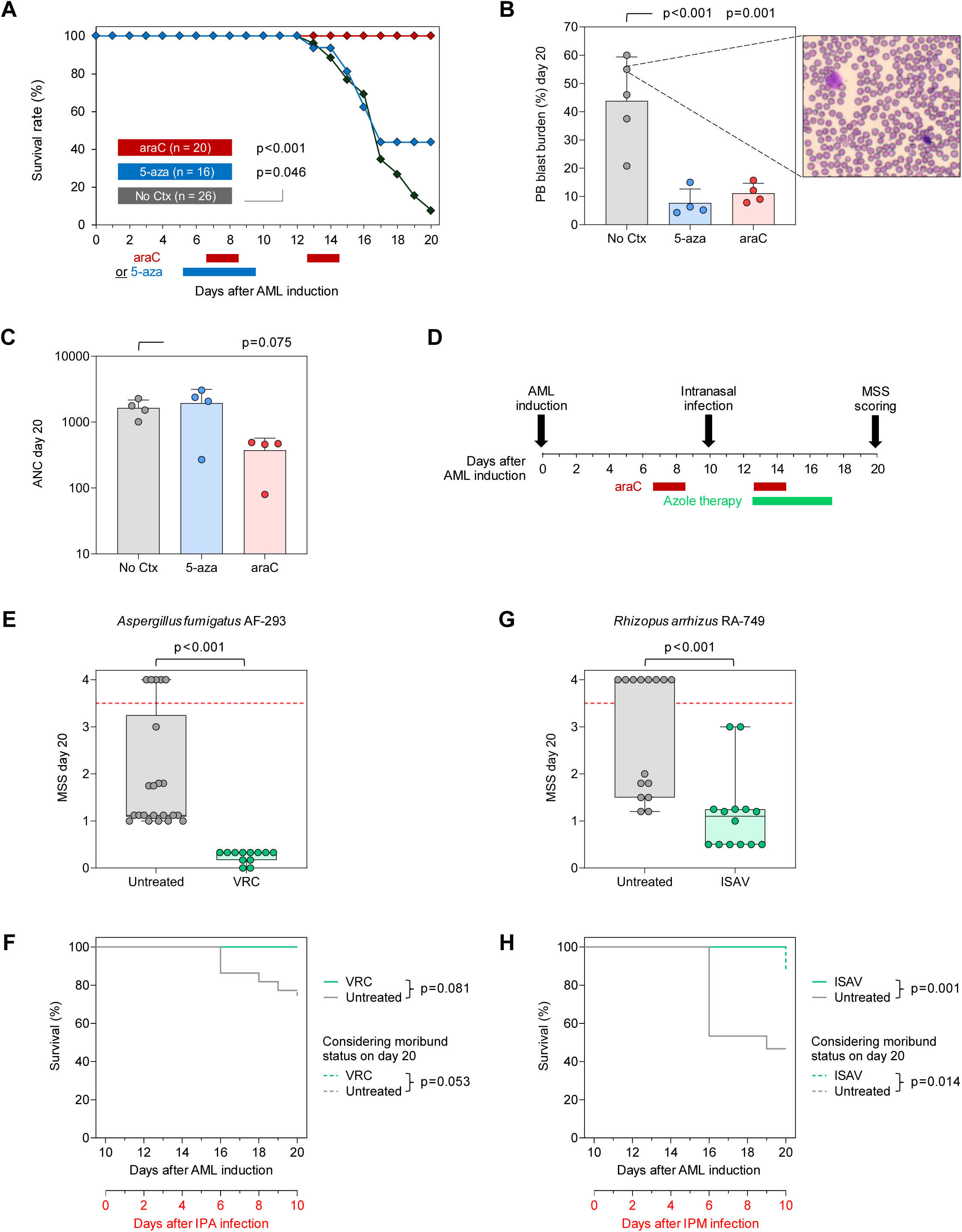
Establishment and validation of a mold pneumonia model in mice with AML and araC chemotherapy. (**A**) Survival curves of mice with C1498-induced AML according to the chemotherapy regimen. N = 16-26 mice per group. Mantel-Cox log-rank test. (**B**) Day-20 peripheral blood blast burden in mice with AML according to the chemotherapy regimen. N = 4-5 mice per group. The insert shows a C1498 blast cell (upper left) and regular lymphocyte (lower right) on a blood smear. Cells in the background are erythrocytes. (**C**) Day-20 ANC according to the chemotherapy regimen. N = 4 mice per group. (**B-C**) Individual data points, mean (columns), and standard deviation (error bars) are shown. One-way analysis of variance with Dunnett’s post-test versus “No Ctx”. (**D**) Timeline for induction of mold pneumonias and antifungal therapy in mice with AML and araC therapy. (**E-H**) Outcomes of mold pneumonias according to pathogen and antifungal therapy. (**E+G**) Day-20 MSS in mice with AML, araC chemotherapy, and IPA (**E**; N = 12-22 mice per group) or IPM (**G**; N = 14-15 mice per group) by treatment arm. Individual data points, quartiles (boxes), and range (whiskers) are shown. Mann-Whitney U test. (**F+H**) Survival curves of mice with AML, araC chemotherapy, and IPA (**E**; N = 12-22 mice per group) or IPM (**G**; N = 14-15 mice per group) by treatment arm. Mantel-Cox log-rank test. <u>Abbreviations:</u> AML = acute myeloid leukemia, ANC = absolute neutrophil count, araC = cytarabine, 5-aza = 5-azacytidine, Ctx = chemotherapy, IPA = invasive pulmonary aspergillosis, IPM = invasive pulmonary mucormycosis, ISAV = isavuconazonium sulfate, MSS = (modified) murine sepsis score, VRC = voriconazole.

High-dose chemotherapy with two cycles of araC fully rescued AML-induced mortality (p<0.001 vs. untreated mice with AML, **Fig. 1A**) and significantly suppressed PB blast burden by day 20 without abrogating blastema entirely (mean, 11%; p=0.001 vs. untreated mice with AML, **Fig. 1B**). In addition to residual blastemia, araC-treated mice showed mild persistent neutropenia by day 20 after AML induction (mean, 375/μL vs. 1,643/μL in untreated mice with AML; p=0.075; normal range 420-2,550/μL) (21) (**Fig. 1C**).

Although a 5-day course of 5-azazitidine, a hypomethylating agent often used in frail patients who are not suitable for intensive chemotherapy (22), suppressed blast burden and modestly improved leukemia-induced mortality (p=0.046 vs. untreated mice with AML, **Fig. 1A**), considerable residual leukemia-induced mortality (56%) rendered this regimen unsuitable for infection studies. Therefore, we focused on araC therapy for all subsequent experiments.

### Establishment of mold pneumonia in mice with AML and araC chemotherapy and validation with antifungal pharmacotherapy

We then performed intranasal infection with *A. fumigatus* conidia on day 10 after AML induction (**Fig. 1D**) when mice had developed severe neutropenia after the first cycle of araC therapy (mean, 97/μL; range, 60-140/μL). We selected a modest inoculum of only 5×10^4^ AF-293 conidia to simulate the pathophysiology of IPA in neutropenic leukemia patients, which commonly represents low-inoculum disease (23). Mice with AML, araC chemotherapy, and IPA infection developed significant distress and had a mortality rate of 23% by day 20 (day 10 post-infection). Antifungal therapy with voriconazole mitigated infection-induced mortality and significantly attenuated day-20 morbidity (median MSS, 0.3 vs. 1.1 in untreated mice; p<0.001) (**Fig. 1E-F**).

To demonstrate the utility of our new AML model for studies of non-*Aspergillus* molds, we also established an IPM model by intranasal infection with 5×10^4^ *R. arrhizus* spores. Severe IPM infection was seen in untreated mice, with 53% mortality by day 20 (day 10 post-infection). Frontline azole therapy with isavuconazonium sulfate fully abrogated mortality and significantly reduced median day-20 MSS from 4.0 to 1.1 (p<0.001; **Fig. 1G-H**).

### Characterization of pulmonary immune dynamics in mice with AML and IPA

For dynamic characterization of pulmonary immune responses to infection in our new model (**Fig. 2A**), we focused on IPA, the most common mold pneumonia in leukemia patients (1). By day 13 (day 3 post-infection), modest transcriptional immune activation was seen in *A. fumigatus*-infected vs. uninfected mice with underlying AML and araC therapy. While few individual transcripts reached significance for differential expression post-infection (**Fig. S2A**), pathway enrichment analysis identified 33 immune-related pathways that were significantly upregulated after IPA infection, including pathways associated with T-helper (Th)-cell activation, induction of cytokine responses, and innate immune defenses by neutrophils and mononuclear phagocytes (**Fig. 2B**, **Appendix 1**). Luminex analysis corroborated modest IPA-induced upregulation of global proinflammatory markers such as interleukins (IL) 1A and 6, along with type-1 and type-2 Th-cell (Th1/Th2) cytokines interferon-gamma (IFN-γ), IL-2, IL-4, and IL-13 (**Fig. 2C**; median-to-median ratios, 1.22-1.34). However, already within 3 days after IPA infection, initial signs of evolving immune paralysis emerged, including upregulation of the “T cell exhaustion signaling pathway” and downregulation of “Natural killer cell signaling” (**Fig. 2B**), along with suppression of several chemokines that are essential for sustained innate immune activation (**Fig. 2C**).

**Figure 2.**
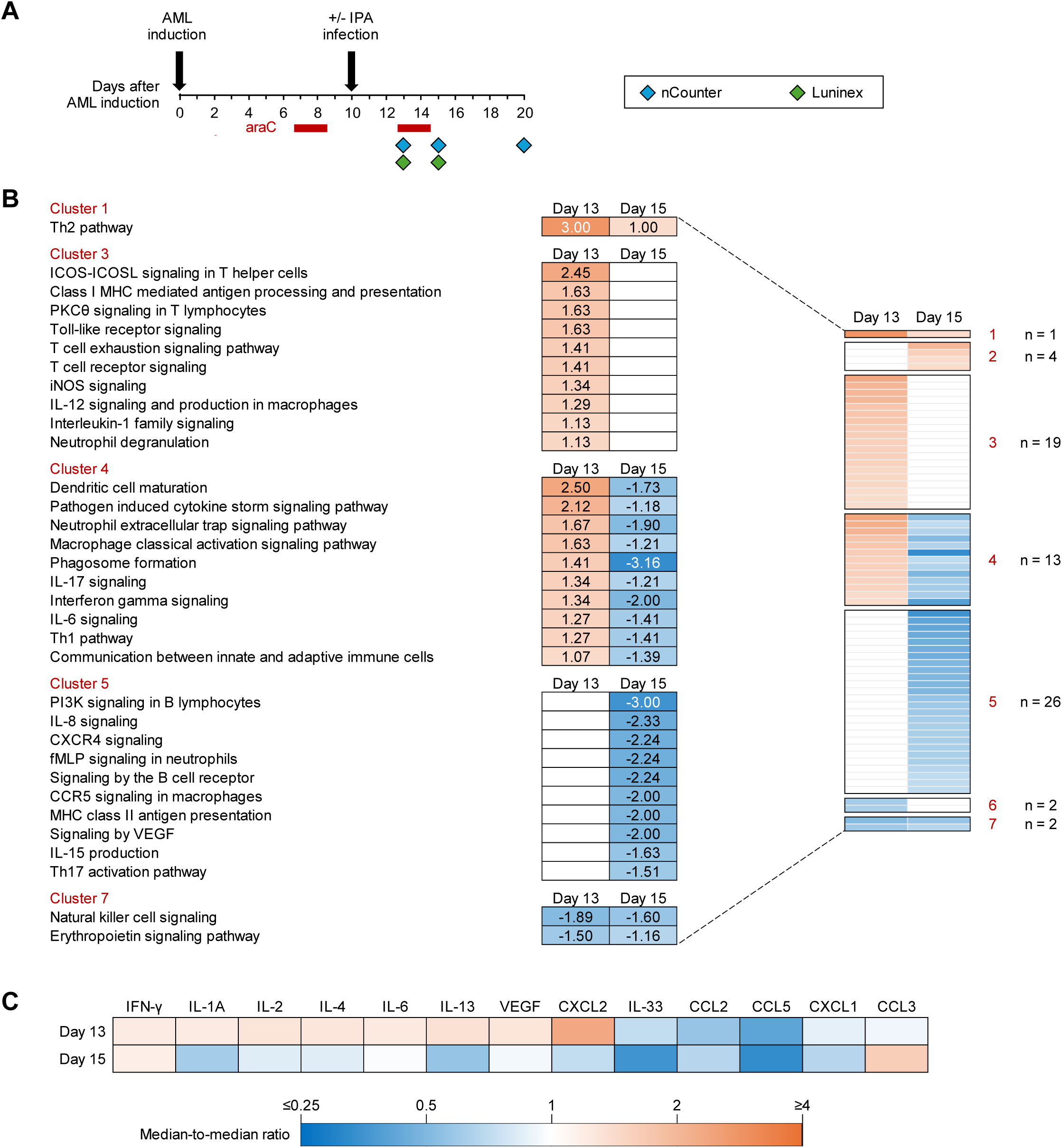
Dynamic characterization of pulmonary immune response to IPA infection in mice with AML and araC chemotherapy. (**A**) Timeline of experimental procedures. (**B**) nCounter-based canonical pathway enrichment analyses on lung tissue of mice with underlying AML and araC chemotherapy according to IPA infection status. Selected immune-related pathways with an absolute z-score ≥1 and Benjamini Hochberg-adjusted p-value <0.05 for at least one of the two timepoints are shown. Orange and blue color indicate significantly greater enrichment in mice with IPA and uninfected mice, respectively. Pathways were selected from a total of 56 immune-related pathways with differential enrichment on days 13 and/or 15. Clusters were based on similarity of day-13/day-15 expression kinetics. N = 3 mice per group. See **Appendix 1** for complete data. (**C**) Normalized (relative) cytokine and chemokine concentrations in lung tissue homogenates from IPA-infected versus uninfected mice with AML and araC therapy. N = 3 mice per group. Data is descriptive, as significance cannot be reached on non-parametric testing with that sample size. <u>Abbreviations:</u> AML = acute myeloid leukemia, araC = cytarabine, C(X)CL/C(X)CR = C-(X-)C motif chemokine ligand/receptor, fMLP = N-formyl-methionyl-leucyl-phenylalanine, IFN-γ = interferon gamma, IPA = invasive pulmonary aspergillosis, ICOS(L) = inducible T-cell co-stimulator (ligand), IL = interleukin, iNOS = inducible nitric oxide synthase, MHC = major histocompatibility complex, PI3K = phosphoinositide 3-kinase, PKCθ = protein kinase C-theta, VEGF = vascular endothelial growth factor.

By day 15 (day 5 post-infection), most early proinflammatory signals and those related to Th activation were either reversed or even suppressed in mice with IPA compared to uninfected mice with AML and araC chemotherapy (**Fig. 2B**). Additional signals of an immunosuppressive environment emerged in IPA-infected animals on individual transcript (**Fig. S2B**) and pathway level (**Fig. 2B**), including surrogates of neutrophil and mononuclear phagocyte dysfunction. Likewise, on protein level, only IFN-γ and CCL3 showed mildly upregulated day-15 concentrations in lung tissue homogenates from mice with IPA, whereas most other cytokines and chemokines were suppressed compared to uninfected controls (**Fig. 2C**).

Despite potential survivor bias in the IPA group, inhibitory signals continued to outweigh immune stimulation in IPA-infected mice by day 20 (10 days post-infection) on individual transcript (**Fig. S2C-D**) and pathway level (**Appendix 1**). Particularly, signs of impaired T-cell function, intercellular communication, and neutrophil function remained prevalent even in mice surviving their IPA infection until day 20 (**Appendix 1**).

Collectively, these data demonstrate a rapid shift from early immune activation to an immunosuppressive environment, with even more rapid evolution of immune dysregulation than previously reported in IPA-infected mice with CPM-induced neutropenia but no underlying leukemia (7).

### Contribution of underlying AML and blastemia to an immunosuppressive environment

Next, we studied whether active leukemia and blastemia contribute to the rapid evolution of immune paralysis after IPA infection. Therefore, we compared pulmonary cytokine and chemokine responses to IPA in our new model with active AML, blastemia, and araC therapy to those in a conventional IPA infection model with CPM-induced neutropenia (**Fig. 3A**). Responses differed strongly and significantly between the two models. Specifically, Th cytokines (e.g., IFN-γ and IL-4) and IL-33 – a pulmonary alarmin involved in damage-induced innate and adaptive immune activation – showed significantly lower lung tissue concentrations in our new AML/araC model, whereas most tested chemokines were induced more potently in the new model compared to the CPM-immunosuppressed group (**Fig. 3B-C**). An additional group with araC chemotherapy but no underlying AML was included to differentiate chemotherapy vs. AML/blastemia-related effects (**Fig. 3A**). Here, differences between the CPM-immunosuppressed model and new AML/araC model tracked closely with the presence of active AML/blastemia, especially attenuation of IFN-γ, IL-4, and IL-33 responses (**Fig. 3B**).

**Figure 3.**
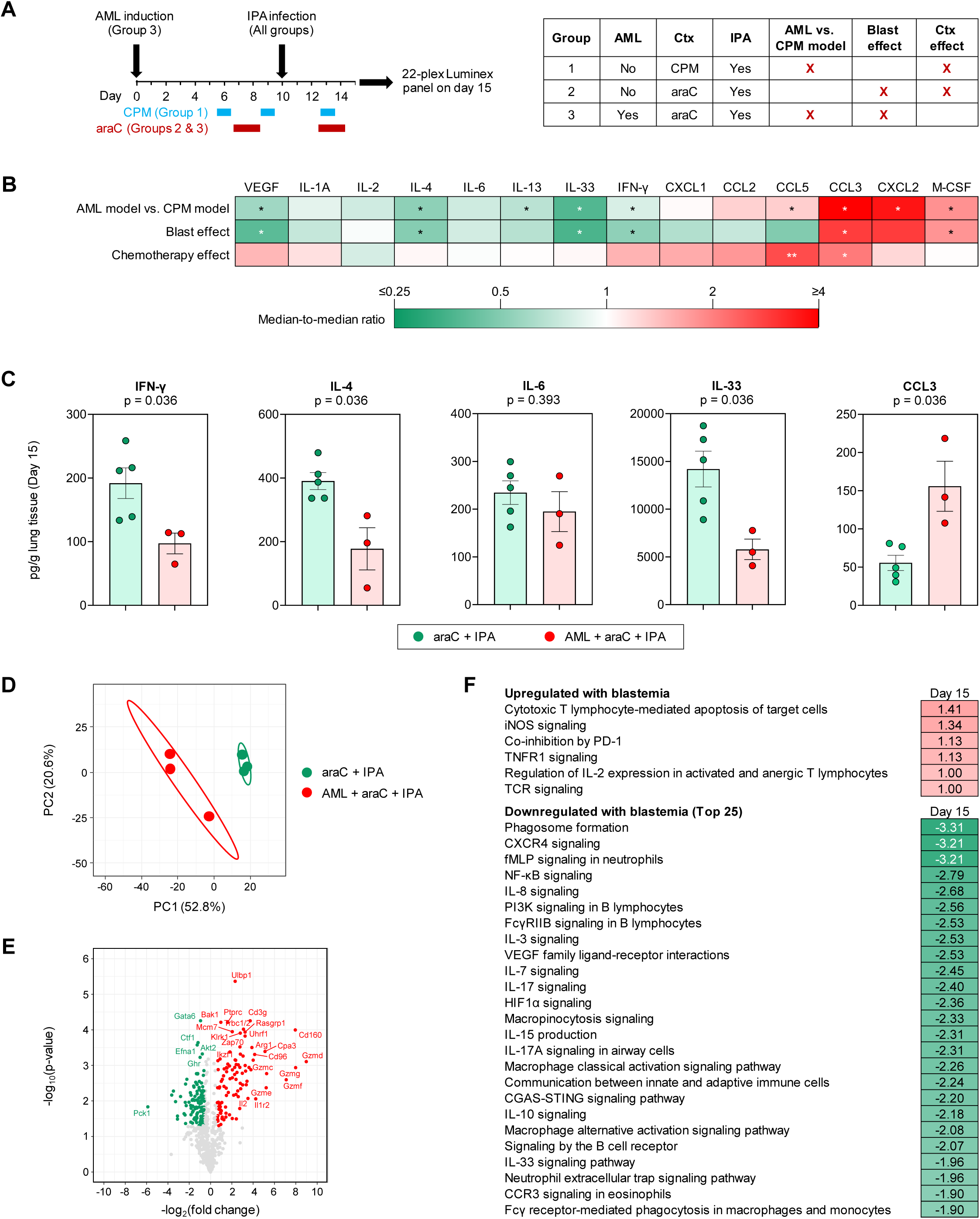
Characterization of blast-induced immune paralysis in mice with AML, araC therapy, and IPA. (**A**) Timeline of experimental procedures and experimental groups for Luminex analyses. (**B**) Normalized (relative) cytokine and chemokine concentrations in lung tissue homogenates according to AML status and immunosuppressive chemotherapy regimen. N = 3-6 mice per group. Mann-Whitney U test. * p<0.05, ** p<0.01. (**C**) Selected individual cytokine concentrations in lung tissue homogenates from mice with araC chemotherapy and IPA infection according to AML status. Mann-Whitney U test. (**D**) Principal component analysis for normalized nCounter data (normalized individual gene read counts on lung tissue homogenates) in mice with araC chemotherapy and IPA infection according to AML status. (**E**) Volcano plot comparing normalized nCounter reads (785 genes) according to AML status. Significantly differentially expressed genes (absolute fold change >1.5, p<0.05) are color-coded. N = 3 mice per group. (**F**) Canonical pathway enrichment analyses on lung tissue of mice with araC therapy and IPA infection according to AML status. Red and teal color indicate significantly stronger or weaker enrichment in mice with AML/blastemia, respectively. All upregulated and the top 25 downregulated immune-related pathways with an absolute z-score ≥1 and Benjamini Hochberg-adjusted p-value <0.05 are shown. N = 3 mice per group. See **Appendix 1** for complete data. <u>Abbreviations</u> (not including individual gene symbols in panel **E**): AML = acute myeloid leukemia, araC = cytarabine, CGAS-STING = cyclic GMP-AMP synthase - stimulator of interferon genes, CPM = cyclophosphamide, Ctx = chemotherapy, C(X)CL/C(X)CR = C-(X-)C motif chemokine ligand/receptor, FcγRIIB = Fc receptor IIb, fMLP = N-formyl-methionyl-leucyl-phenylalanine, HIF1α = hypoxia-inducible factor 1 alpha, IFN-γ = interferon gamma, IPA = invasive pulmonary aspergillosis, ICOS(L) = inducible T-cell co-stimulator (ligand), IL = interleukin, iNOS = inducible nitric oxide synthase, M-CSF = macrophage colony stimulating factor, NF-κB = nuclear factor kappa B, NK = natural killer (cell), PC = principal component, PD-1 = programmed cell death protein 1, PI3K = phosphoinositide 3-kinase, TNFR = tumor necrosis factor receptor, TCR = T-cell receptor, VEGF = vascular endothelial growth factor.

To further characterize the impact of active AML and blastemia on the pulmonary immune environment after IPA infection, we performed nCounter analyses on lung tissue from IPA-infected mice that received two cycles of araC chemotherapy, with and without prior C1498 cell inoculation. Day-15 transcriptional profiles of the two groups formed distinct clusters (**Fig. 3D**), with 223 significantly differentially expressed transcripts (**Fig. 3E**). Although 100 individual transcripts were upregulated in mice with AML/blastemia, particularly genes related to cytotoxic T-cell signaling (e.g., *Gzmb*, *Gzmd*, *Casp3*; **Fig. S3**), these genes yielded relatively limited functional enrichment. Thus, only 6 immune-related pathways were significantly upregulated in mice with underlying AML/blastemia vs. araC alone, including pathways associated with cytotoxic T-cell responses and “Co-inhibition by PD-1”, a major immune checkpoint pathway (**Fig. 3F**). PD-1 was also upregulated 2.44-fold (mean) on individual transcript level (*Pdcd1*; p=0.021) (**Fig. S3**).

In contrast, the 123 downregulated transcripts showed substantially broader and more statistically significant functional enrichments. Forty-eight immune-related pathways were significantly suppressed in IPA-infected mice with underlying AML/blastemia vs. araC alone, including major cytokine pathways and pathways related to neutrophil, macrophage, NK-cell, and B-cell activation (**Fig. 3F**, **Appendix 1**). Suppressed activation of these lineages in mice with AML/blastemia compared to those with araC alone was confirmed on individual transcript level (**Fig. S3**). Furthermore, enhanced cytotoxic cell activity (p<0.001) with concomitant suppression of macrophage (p=0.017) and B-cell activity (p=0.038) in mice with underlying AML was confirmed by transcript abundance scoring (**Fig. S4**).

Taken together, these observations highlight a profound and independent impact of active AML and blastemia on antifungal immune defense and suggest convergence of both AML- and infection-induced immune dysregulation in our new model.

### Restoration of antifungal immune defense with PD-L1-targeted immune checkpoint blockade

Given the severe and multifactorial immune deficits in our new model, we then studied whether immune ICI therapy retains activity and promotes abatement of IPA in leukemic mice. Therefore, mice with AML, araC chemotherapy, and IPA infection received two sub-oncologic doses of 250 μg/kg anti-PD-L1 or isotype control (mock therapy) on days 13 and 15 (3 and 5 days post-infection; **Fig. 4A**). No signs of toxicity were observed after anti-PD-L1 administration. Even without concomitant antifungal pharmacotherapy, anti-PD-L1 significantly reduced median day-20 MSS from 2.0 to 0.0 compared to isotype control (p<0.001, **Fig. 4B**) and restored 20-day survival rates from 65% to 100% (p=0.004; p=0.023 when considering moribund status at endpoint; **Fig. 4C**).

**Figure 4.**
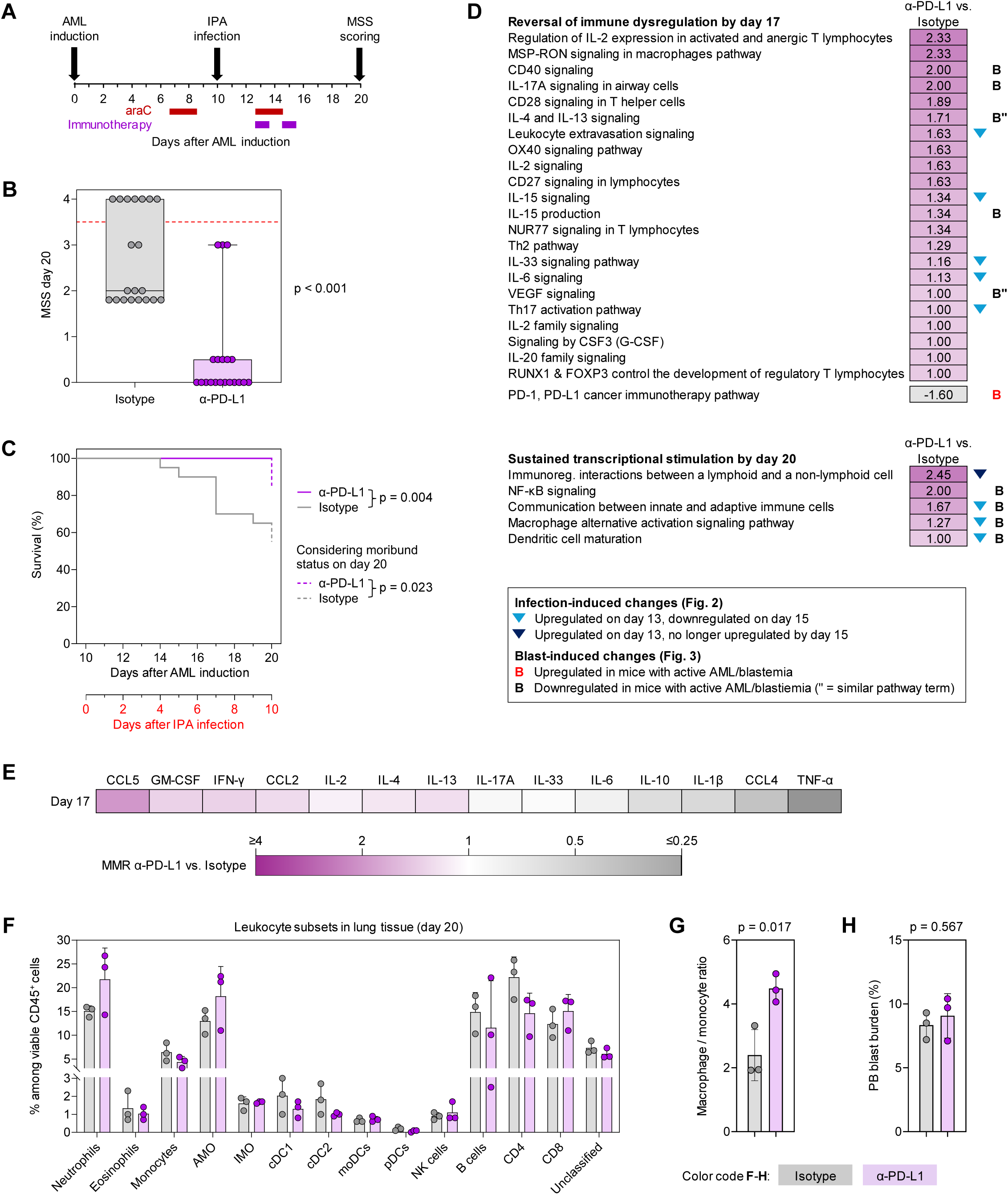
Response to α-PD-L1 immunotherapy in IPA-infected mice with AML and araC chemotherapy. (**A**) Timeline of experimental procedures and therapeutic interventions. (**B**) Day-20 MSS of mice with AML, araC therapy, and IPA infection by treatment arm. Individual data points, quartiles (boxes), and range (whiskers) are shown. Mann-Whitney U test. (**C**) Survival curves by treatment arm. Mantel-Cox log-rank test. (**B-C**) N = 20 mice per group. (**D-E**) nCounter-based canonical pathway enrichment in lung tissue collected on days 17 and 20 by treatment arm. Suppression of the “PD-1, PD-L1 cancer immunotherapy pathway” and selected upregulated immune-related pathways with a z-score ≥1 and Benjamini Hochberg-adjusted p-value <0.05 are shown. Purple and grey color indicate significantly greater enrichment after α-PD-L1 and isotype therapy, respectively. (**E**) Normalized (relative) cytokine and chemokine concentrations in lung tissue homogenates according to the treatment arm. Data is descriptive, as significance cannot be reached on non-parametric testing with n = 3 specimens per group. (**F**) Flow cytometric characterization of leukocyte subsets in lung tissue homogenates on day 20 according to the treatment arm. (**G**) Macrophage (AMO + IMO)/monocyte ratio on day 20 according to the treatment arm. (**H**) Peripheral blood blast burden on day 20 according to the treatment arm. (**D-G**) N = 3 mice per group, timepoint, and readout. (**F-H**) Individual datapoints, means, and standard deviation are shown. Mann-Whitney U test (no significant findings in **F**). <u>Abbreviations:</u> α = anti, AML = acute myeloid leukemia, AMO = alveolar macrophages, araC = cytarabine, CCL = C-C motif chemokine ligand, CD = cluster of differentiation, cDC = conventional dendritic cells, FOXP3 = forkhead box P3, G(M)-CSF = granulocyte (macrophage) colony stimulating factor, IFN-γ = interferon gamma, IL = interleukin, IMO = interstitial macrophages, IPA = invasive pulmonary aspergillosis, MMR = median-to-median ratio, moDCs = monocyte-derived dendritic cells, MSP-RON = macrophage stimulating protein & *recepteur d’origine nantais*, MSS = (modified) murine sepsis score, NF-κB = nuclear factor kappa B, NK = natural killer (cells), NUR77 = nuclear receptor 77, OX40 = costimulatory receptor OX40 (CD134), PD-1 = programmed cell death protein 1, pDCs = plasmacytoid dendritic cells, PD-L1 = programmed death ligand 1, PD-1 = programmed cell death protein 1, RUNX1 = runt-related transcription factor 1, Th = T-helper (cell), VEGF = vascular endothelial growth factor.

nCounter analysis on day 17 confirmed successful suppression of the “PD-1, PD-L1 cancer immunotherapy pathway” and identified 22 significantly upregulated immune-related pathways after anti-PD-L1 vs. isotype treatment, most of which were associated with enhanced T-cell functionality and intercellular communication (**Fig. 4D**). Notably, 10 of these 22 pathways (45%) overlapped with those suppressed on day 15 in untreated mice as a surrogate of either IPA- and/or AML/blastemia-induced immune paralysis (**Fig. 4D**). Luminex analyses corroborated enhanced pulmonary Th cytokine and growth factor signaling in mice with IPA receiving anti-PD-L1 therapy, whereas global proinflammatory cytokines (TNF-α, IL-6) tended to be suppressed compared to isotype-treated mice, consistent with resolution of IPA infection (**Fig. 4E**).

Only few pathways showed sustained upregulation until day 20 in mice that received anti-PD-L1 vs. isotype therapy (**Fig. 4D**). However, flow cytometric phenotyping of leukocyte subsets in lung tissue homogenates on day 20 revealed modestly elevated proportions of neutrophils and alveolar macrophages (**Fig. 4F**), resulting in a markedly increased neutrophil-to-lymphocyte ratio (mean, 0.60 vs. 0.30) and significantly increased macrophage-to-monocyte ratio (mean, 4.48 vs. 2.40, p=0.017, **Fig. 4G**).

Lastly, we assessed PB blast burden to determine whether improved blast clearance after sub-oncologic dosing of anti-PD-L1 therapy – compared to isotype control – may have contributed to enhancement of antifungal immunity. However, both treatment groups had largely similar day-20 blast burden of 8.3% (isotype) and 9.1% (anti-PD-L1), respectively (p=0.567; **Fig. 4H**), consistent with the range of values seen after araC chemotherapy without immunotherapy (**Fig. 1B**).

Collectively, these pilot data indicate partial restoration of AML/blastemia- and IPA-induced immune paralysis, improved T-cell functionality, and enhanced pulmonary accumulation of innate effector cell populations after anti-PD-L1 therapy, resulting in a strong and significant morbidity and mortality benefit compared to isotype control.

## Discussion

The lack of pathophysiologically representative preclinical models capturing the nuanced host characteristics of contemporary high-risk patients is thought to be a key driver of the bench/bedside disconnect in translational mycology, especially for immunotherapy studies (8). As numbers of IMI patients with active, relapsed, or refractory leukemia are increasing (24–26), animal models reflecting the complex and pleiotropic immune insults due to cytotoxic therapy, blastemia, and immuno-metabolic dysregulation are warranted to advance preclinical mycology research.

The syngeneic cell line-based C1498 mouse model has been widely adopted to study AML pathogenesis, tumor-host interactions, and therapeutic modalities (27,28). Although different phenotypes have been described historically, comprehensive cytochemical and flow cytometric profiling established a predominantly acute myelomonocytic leukemia phenotype (29). Recent whole genome and whole transcriptome sequencing analyses of C1498 cells revealed numerous genomic and genetic events associated with high-risk AML, including biallelic disruption of *Trp53*, *Myc* tandem duplication, and deletions presumed to functionally mirror human del(5q) and del(7q) AML (30). Consistent with our survival data, C1498 cells are known to reliably induce rapidly lethal leukemia with aggressive extramedullary infiltration in immunocompetent C57BL/6 mice (27,30). From a feasibility perspective, the C1498 AML model seems well-positioned for – often resource-constrained – experimental mycology laboratories, as it does not require specialized equipment, manipulation of oocytes or embryonic stem cells, bone marrow conditioning by irradiation or cytotoxic therapy, or the use of humanized mice.

Although prone to relapse after araC monotherapy, the C1498 model displays moderate short-term responsiveness to araC (31,32), yielding sufficient timelines to study fungal immunobiology, antifungal therapy, and immunotherapy. Importantly, our mice had significant residual blastemia after araC therapy, allowing us to capture combined immune compromise due to both neutropenia and blast-induced immune dysregulation. Our published clinical data in patients with acute leukemias identified a very low blastemia index equivalent to only 90 blasts/μL blood over 24 hours as the prognostic threshold for excess 6-week mortality after IPA diagnosis (14). Although these data are not directly transferable to mice, estimated blastemia indices in our araC-treated mice vastly exceeded that threshold with a mean day-20 PB blast burden of 1,236/μL (data not shown).

Although their specific role in antifungal immunity remains incompletely understood, AML blasts employ various immune escape and suppression mechanisms (12), including stimulation of regulatory T-cell cytokines (33), arginase II-induced impairment of T-cell and mononuclear phagocyte function (34), immuno-metabolic dysregulation (35), and checkpoint signaling (36). In particular, immune escape via the PD-1/PD-L1 checkpoint pathway was demonstrated in mice with C1498-induced AML (27). Indeed, our transcriptional analyses and cytokine/chemokine profiling identified pleiotropic surrogates of AML/blast-induced immune compromise, including attenuation of Th cytokine production, functional impairment of neutrophils, macrophages, and B cells, and induction of checkpoint signaling. This profoundly immunosuppressive environment likely contributed to significant morbidity and mortality seen after IPA and IPM infection in our model despite the relatively low fungal inoculum.

On the other hand, several genes and pathways associated with CD8-cell signaling were upregulated in lungs of mice with underlying AML, consistent with greater abundance of cytotoxic cells (**Fig. S4**). Although CD8-cell counts were described as a protective prognostic determinant in IPA patients (37), their expansion only in the presence of underlying AML and blastemia suggests that excess cytotoxic cell abundance reflects malignancy-reactive clones stimulated by blast-expressed antigens (38). Although not confirmed experimentally (e.g., by T-cell receptor sequencing), these cells are therefore unlikely to promote functional anti-mold defense in our model. Moreover, patients and mice with AML frequently display CD8-cell dysfunction, exhaustion, and senescence, in part driven by checkpoint and ZEB1 signaling (39,40), consistent with blast-induced upregulation of PD-1 signaling in our model.

Demonstrating early attenuation of proinflammatory responses and rapidly emerging signals of T-cell suppression and exhaustion in IPA-infected vs. uninfected mice with AML and araC therapy, our data further add to the mounting evidence of IMI-induced immune paralysis and dysregulation. Interestingly, the swift shift from initial immune activation after IPA infection to immune paralysis and exhaustion occurred even more rapidly than in our conventional, CPM-immunosuppressed IPA/IPM model without underlying leukemia (7). This observation further supports the convergence of AML- and infection-induced immune paralysis and exhaustion in our new AML model, causing multiple breaches to antifungal defenses in addition to chemotherapy-induced neutropenia. Multifactorial immune dysregulation was also supported by clinical data showing rapid onset of predominantly PD-1-driven T-cell exhaustion in IMI patients after IPA or IPM diagnosis compared to both uninfected cancer patients and healthy controls (41).

Even in this background of profound multifactorial immune dysregulation and exhaustion, mice were responsive to early anti-PD-L1 therapy, which strongly and significantly improved morbidity and mortality after IPA infection. Mechanistically, most upregulated transcriptional pathways in anti-PD-L1 vs. isotype-treated mice clustered around enhanced – or restored – T-(helper) cell activation (e.g., IL-2, CD28, and OX40 signaling), which was consistent with significantly greater concentrations of Th1 and Th2 cytokines in lung tissue after anti-PD-L1 therapy. Additionally, pulmonary concentrations of growth factors and chemokines (GM-CSF, CCL2, CCL5) associated with neutrophil and macrophage chemotaxis, activation, and survival, were elevated after anti-PD-L1 therapy, consistent with increased pulmonary accumulation of neutrophils and alveolar macrophages. Inversely, classical inflammation markers such as IL-1β and TNF-α were less abundant in the lungs of IPA-infected mice after anti-PD-L1 therapy. This observation may be due to rapidly attenuated infection severity in mice receiving anti-PD-L1, possibly counterbalancing immunotherapy-induced enhancement of pulmonary immune defenses in our bulk (organ-level) gene expression and Luminex analyses. Rapid attenuation of IPA severity after anti-PD-L1 therapy (7), plus survivor bias in the isotype-treated group, may also explain the relatively small number of transcriptional pathways showing sustained ICI-induced upregulation until day 20. However, single-cell and spatially resolved analyses would be warranted to dissect these interrelated and counteractive effects in future studies.

Furthermore, we explored the possibility that anti-PD-L1-mediated benefits on anti-*Aspergillus* defense may be partially due to improved blast clearance. This “double-hit hypothesis” of a dual effect of ICIs on both anti-infection immunity and the underlying HM (42) has been supported by a recent clinical case report of a refractory lymphoma patient with disseminated mucormycosis showing improvement of both malignancy and infection control after ICI therapy (43). However, anti-PD-L1 did not change PB blast burden in our model. Although PD-1/PD-L1 inhibitors were reported to have modest activity against C1498-induced AML (27), the lack of such activity in our model is likely due to our toxicity-optimized sub-oncologic dosing for antifungal immunotherapy (7,16,44). Additionally, we only assessed blast counts and did not analyze ICI effects on blast differentiation, secretory activity, or expression of co-inhibitory receptors on blast cells.

Several limitations of our study need to be acknowledged. Firstly, a cell line-based model cannot capture the genetic and functional diversity of human AML blasts, and the syngeneic, non-humanized nature of the model complicates testing of human blasts without major protocol modifications. Secondly, our assessment of chemotherapy response focused on PB blast burden while not analyzing end organ infiltration, including pulmonary or bone marrow blast burden. Inversely, our immunological studies focused on dysfunctional immune defense at the site of infection (i.e., the lung) and did not involve systematic comparisons between lung- and blood-based data. Thirdly, proof-of-concept immunotherapy studies with anti-PD-L1 did not include conventional antifungal therapy. Given the significant benefit of voriconazole therapy against IPA in our model, the relatively low residual morbidity would have precluded clinical assessment of an add-on benefit of immunotherapy; thus, a higher fungal inoculum causing more severe infection would be required for informative combination therapy studies. Our study also did not capture genus-, species-, and isolate-dependent variation in immunobiology and response to immunotherapy. Lastly, our model did not include other underlying risk factors for poor IMI outcomes, such as breakthrough IMI, bacterial or viral co-infection, metabolic dysregulation (e.g., hypoalbuminemia), other comorbidities, or old age, albeit the model may be adapted to capture additional variables in the future.

In summary, we established and validated a new mouse model of mold pneumonia in the background of underlying AML that captures compound immune compromise due to blast- and infection-induced immune dysregulation in addition to chemotherapy-induced neutropenia. In the future, this model is anticipated to provide a unique toolbox to study new antifungals, anti-virulence agents, host-targeted therapeutics, and multimodal IMI management in a translationally relevant setting, and may also be adaptable to other pathogen classes and coinfection scenarios. As the AML treatment landscape is rapidly evolving toward differentiation therapy, molecular therapy, and next-generation immunotherapies (45), our model may be uniquely suited to study additional effects of these modalities on anti-infection immunity by capturing both direct immune interference and therapy-driven changes to blast biology. Lastly, our findings underscore the promise of early immunostimulatory ICI therapy as part of IMI management, even in a severely suppressive host immune environment with active malignancy and aggressive chemotherapy.

## Acknowledgements

This study was supported by the National Institute of Allergy and Infectious Diseases under grants R03 AI166285 (to DPK [PI] and SW [Co-I]), P01 AI186818 (Project 3; to DPK [PI] and SW [Co-I]), K01 AI192505 (to SW), and by the National Heart, Lung, and Blood Institute under grant R35 HL144805 (to SEE). Additional support was provided by MD Anderson Cancer Center Institutional Research Grant 2022-00060729 (to SW) and the Robert C. Hickey Chair for Clinical Care endowment (to DPK). Data generation was supported by MD Anderson’s Advanced Technology Genomics Core (ATGC), which receives partial support from the National Cancer Institute Cancer Center Support Grant P30 CA016672 to MD Anderson Cancer Center. Support from grant P30 CA016672 also included animal housing and care in the Research Animal Support Facility (RASF).The research reported in this manuscript was not directly funded through grant P30 CA016672 and is not within the scope of such grant.

## Footnote Page

### Authorship Contributions

SW and DPK designed the study and acquired funding. SW, NDA, JPG, LM, LR, MMK, UB, DPP, and JJT performed experiments. SW, JPG, and LR analyzed and visualized data. SW, SEE, and DPK supervised the study. SW and DPK wrote the manuscript. NDA, LM, LR, MMK, UB, JJT, and SEE edited the manuscript. All authors approved the final version of the manuscript.

