## Supplementary Materials for "Anti-PD-L1 restores blast- and infection-induced immune paralysis in mice with acute myeloid leukemia and mold pneumonia"

#### Supplement

### Supplementary Methods

#### Preparation of C1498 cells

C1498 AML cells (American Type Culture Collection; TIB-49) were cultured in Dulbecco's Modified Eagle's Medium (DMEM; Corning) + 10% fetal calf serum (FCS; Alkali Scientific) at 37 ˚C, 5% $CO_2$. Cells were passaged every 3-4 days. To prepare C1498 cell suspensions for intravenous administration in mice, cells were washed with saline (centrifugation steps, 5 min at 300×*g*), resuspended in sterile 0.9% saline (Teknova), and counted with a Neubauer hemocytometer. Cell density in the inoculum suspension was adjusted to $5×10^6$/mL (= $1×10^6$ cells in 200 µL). For quality control, cell viability (≤5% trypan blue-positivity; Sigma-Aldrich) and sterility (Sabouraud dextrose agar plates; Research Products International) were confirmed.

#### Preparation of fungal inocula

*Aspergillus fumigatus* (reference isolate AF-293, American Type Culture Collection) and *Rhizopus arrhizus* (clinical isolate RA-749 from MD Anderson Cancer Center) were cultured on Sabouraud dextrose agar for 2 days at 35 °C. Conidia/spores were harvested, passed through a 40-µm cell strainer to remove residual mycelium, washed twice with phosphate-buffered saline, and counted with a hemocytometer.

#### Cyclophosphamide immunosuppression

In one series of experiments (**Figure 3**), mice were immunosuppressed by intraperitoneal administration of cyclophosphamide (Sandoz Pharmaceuticals), with doses of 250 mg/kg 4 days prior to infection (i.e., day 6 when aligned with the experimental timelines for the groups with underlying AML), 150 mg/kg 1 day prior to infection (i.e., day 9), and 100 mg/kg twice weekly after infection (i.e., on days 13 and 16).

### Supplementary Table

**Table S1. Flow cytometric markers for pulmonary leukocyte phenotyping.**

| Marker | Fluorophore | Clone | Manufacturer | Catalog No. |
|---|---|---|---|---|
| Viability dye | Ghost Dye UV450 | — | Tonbo Biosciences | 13-0863 |
| CD45 | Brilliant Violet 510 | 30-F11 | BioLegend | 103137 |
| MHC II | Brilliant Ultraviolet 805 | 2G9 | BD Biosciences | 748707 |
| CD64 | PE-Cy5 | X54-5/7.1 | BioLegend | 139332 |
| Ly-6C | Brilliant Ultraviolet 563 | HK1.4 | Thermo Fisher Scientific | 364-5931-82 |
| Ly-6G | PerCP-Cy5.5 | 1A8 | BioLegend | 127616 |
| Siglec-F | PE | E50-2440 | Thermo Fisher Scientific | 12-1702-82 |
| CD11b | Brilliant Violet 421 | M1/70 | Thermo Fisher Scientific | 404-0112-82 |
| CD11c | Brilliant Violet 711 | N418 | Thermo Fisher Scientific | 407-0114-82 |
| F4/80 | Brilliant Violet 750 | BM8 | BioLegend | 123173 |
| CD103 | Brilliant Ultraviolet 737 | 2E7 | Thermo Fisher Scientific | 367-1031-82 |
| CD192 (CCR2) | RealBlue 670 | 475301 | BD Biosciences | 770678 |
| CD4 | Brilliant Violet 650 | RM4-5 | Thermo Fisher Scientific | 416-0042-82 |
| CD8a | Brilliant Ultraviolet 496 | 53-6.7 | Thermo Fisher Scientific | 364-0081-82 |

### Supplementary Figures

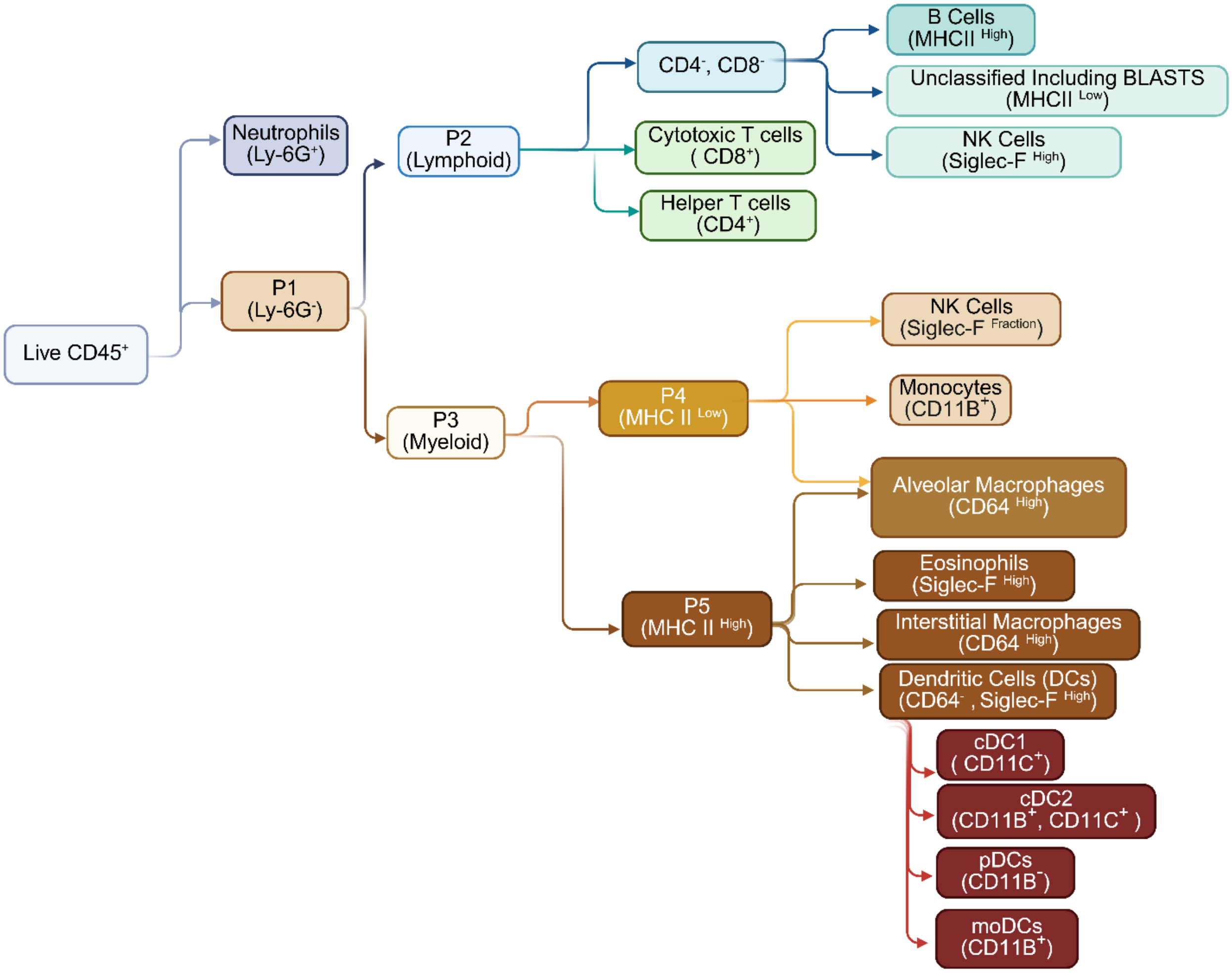


**Figure S1. Gating hierarchy for flow cytometric analyses.**

Single-cell suspensions were first identified as live leukocytes (Ghost Dye $UV450^-$, $CD45^+$) after exclusion of debris and doublets. Neutrophils were identified as $SSC^{high}$/$Ly\text{-}6G^+$ cells. The remaining fraction (P1) was differentiated into P2 (lymphoid) and P3 (myeloid) populations based on CD11b/CD11c expression. P2 (lymphoid) cells were further subdivided into $CD4^+$ and $CD8^+$ T cells, with the double-negative ($CD4^-$/$CD8^-$) gate containing B cells, few NK cells, and unclassified events including blasts. P3 cells (myeloid) cells were subdivided by MHCII expression before further resolving mononuclear cell populations, including the main NK-cell population, alveolar macrophages, interstitial macrophages, monocytes, and dendritic cell (DC) subsets (cDC1, cDC2, pDCs, and moDCs).

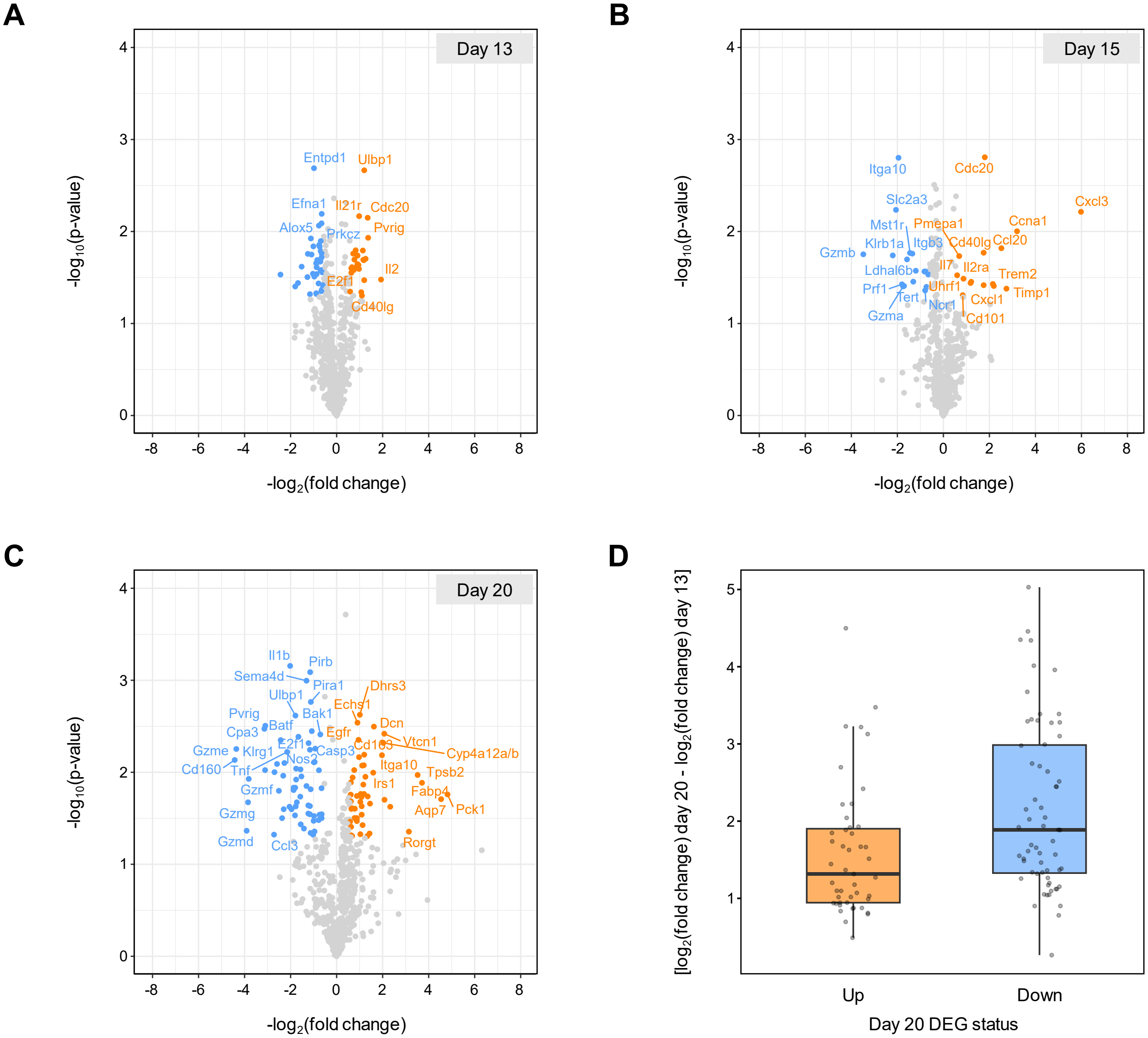

A
Day 13
$-log_{10}$(p-value)
4
3
2
1
0
Entpd1
Ulbp1
Efna1
Il21r
Cdc20
Alox5
Prkcz
Pvrig
Il2
E2f1
Cd40lg
-8 -6 -4 -2 0 2 4 6 8
$-log_2$(fold change)
B
Day 15
$-log_{10}$(p-value)
4
3
2
1
0
Itga10
Cdc20
Slc2a3
Cxcl3
Mst1r
Pmepa1
Ccna1
Klrb1a
Itgb3
Cd40lg
Ccl20
Gzmb
Ldhal6b
Il7
Il2ra
Trem2
Prf1
Tert
Uhrf1
Timp1
Gzma
Ncr1
Cxcl1
Cd101
-8 -6 -4 -2 0 2 4 6 8
$-log_2$(fold change)
C
Day 20
$-log_{10}$(p-value)
4
3
2
1
0
Il1b
Pirb
Sema4d
Pira1
Dhrs3
Ulbp1
Echs1
Pvrig
Bak1
Batf
Dcn
Cpa3
Egfr
E2f1
Cd103
Vtcn1
Gzme
Klrg1
Casp3
Cyp4a12a/b
Cd160
Tnf
Nos2
Itga10
Tpsb2
Gzmf
Irs1
Fabp4
Gzmg
Aqp7
Pck1
Gzmd
Ccl3
Rorgt
-8 -6 -4 -2 0 2 4 6 8
$-log_2$(fold change)
D
[$log_2$(fold change) day 20 - $log_2$(fold change) day 13]
5
4
3
2
1
Up
Down
Day 20 DEG status


**Figure S2**

**Figure S2. Volcano plots comparing relative gene expression in lung tissue according to IPA infection status.**

(**A-C**) Differential gene expression data comparing mice with IPA versus uninfected mice with AML and araC therapy on days 13 (**A**), 15 (**B**), and 20 (**C**) (days 3, 5, and 10 post-infection) by nCounter (785-plex Immune Exhaustion panel). Significantly differentially expressed genes (absolute fold change >1.5, $p<0.05$) are color-coded, with orange and blue indicating stronger expression in mice with IPA and uninfected mice, respectively. N = 3 mice per group and timepoint. (**D**) Tukey-style boxplots showing the absolute differences in $\log_2$ fold change between days 13 and 20 for genes significantly downregulated (blue) or upregulated (orange) at day 20. Each point represents an individual gene. Abbreviations (not including individual gene symbols): AML = acute myeloid leukemia, araC = cytarabine, DEG = differentially expressed gene, IPA = invasive pulmonary aspergillosis.

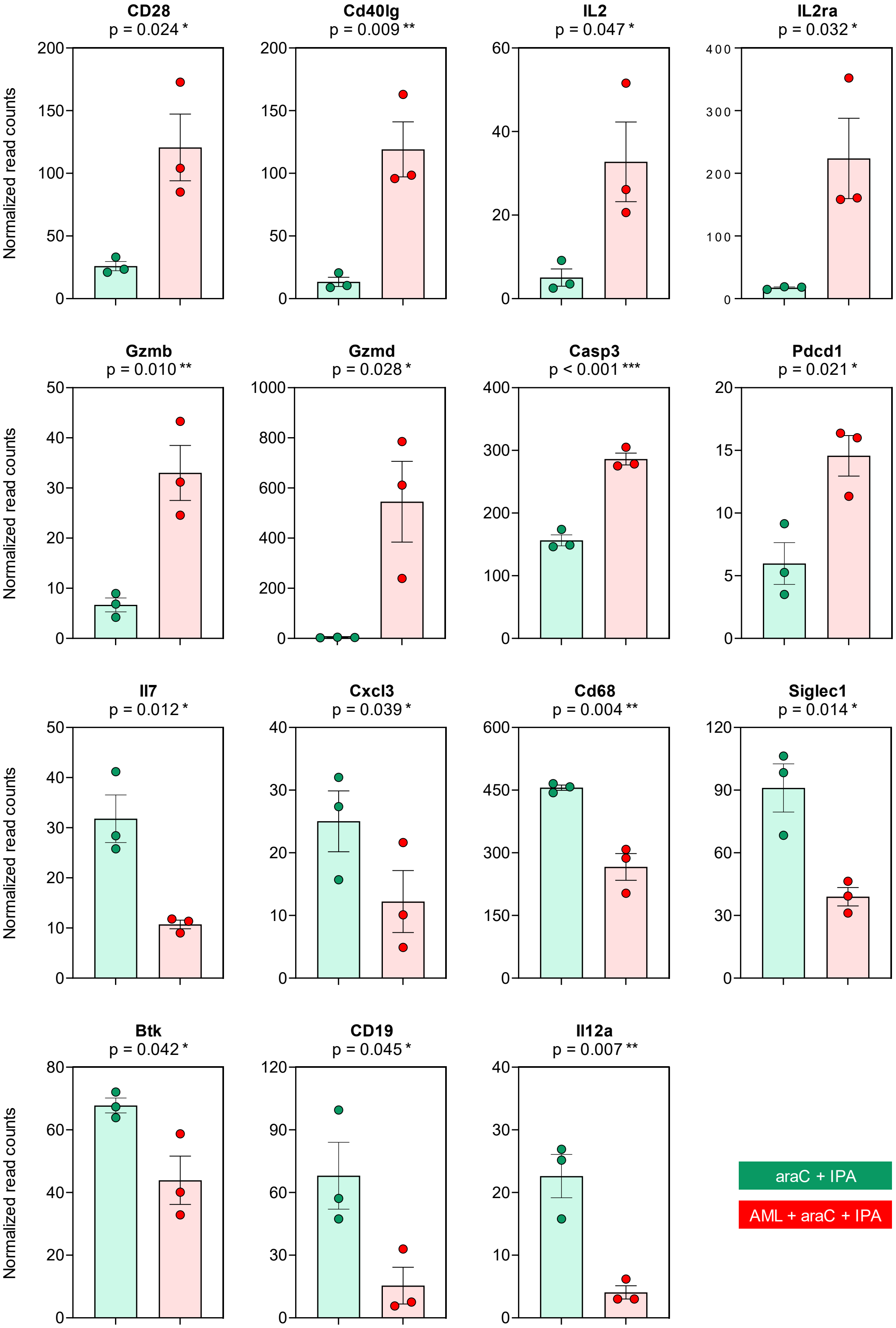

Normalized read counts
CD28
p = 0.024 *
0 50 100 150 200
Cd40lg
p = 0.009 **
0 50 100 150 200
IL2
p = 0.047 *
0 20 40 60
IL2ra
p = 0.032 *
0 100 200 300 400
Normalized read counts
Gzmb
p = 0.010 **
0 10 20 30 40 50
Gzmd
p = 0.028 *
0 200 400 600 800 1000
Casp3
p < 0.001 ***
0 100 200 300 400
Pdcd1
p = 0.021 *
0 5 10 15 20
Normalized read counts
Il7
p = 0.012 *
0 10 20 30 40 50
Cxcl3
p = 0.039 *
0 10 20 30 40
Cd68
p = 0.004 **
0 150 300 450 600
Siglec1
p = 0.014 *
0 30 60 90 120
Normalized read counts
Btk
p = 0.042 *
0 20 40 60 80
CD19
p = 0.045 *
0 30 60 90 120
Il12a
p = 0.007 **
0 10 20 30 40
araC + IPA
AML + araC + IPA


**Figure S3**

**Figure S3. Representative gene expression data for AML/blast interference with pulmonary immune response to IPA infection.**

Individual transcript-level gene expression data in lung tissue homogenates from mice with araC therapy and IPA infection, with or without underlying AML/blastemia. Representative transcripts were selected from nCounter-based gene expression analyses on day 15 (day 5 post-infection). N = 3 mice per group. Unpaired two-tailed t-test. Abbreviations (not including individual gene symbols): AML = acute myeloid leukemia, araC = cytarabine, IPA = invasive pulmonary aspergillosis.

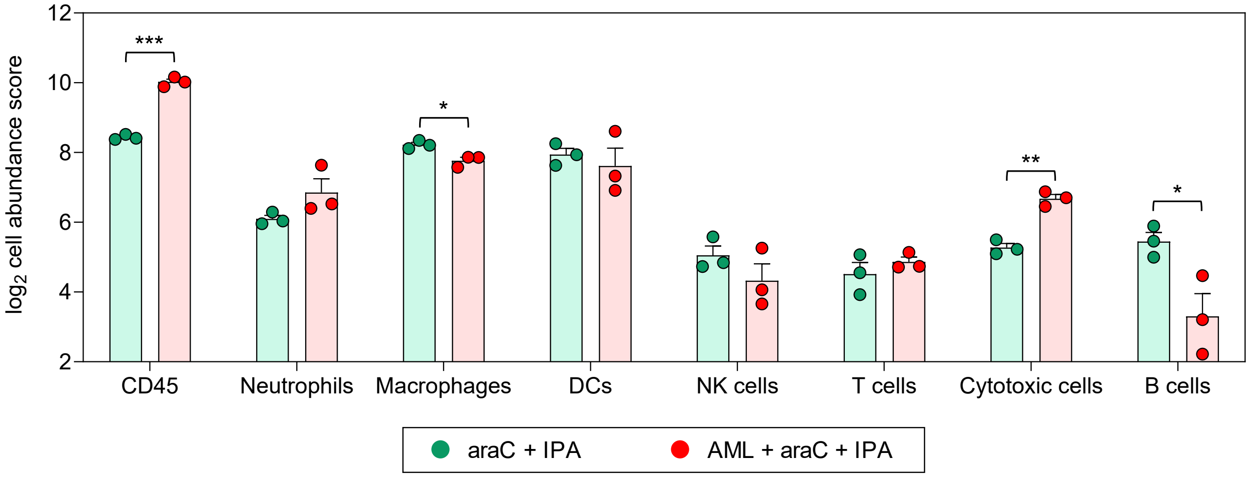


**Figure S4. Impact of underlying AML on pulmonary leukocyte accumulation after IPA infection.**

Transcriptional cell profiling in lung tissue homogenates from mice with araC therapy and IPA infection, with or without underlying AML/blastemia. The analysis was performed using nCounter data on day 15 (day 5 post-infection). N = 3 mice per group. Mann-Whitney U test. * $p<0.05$, ** $p<0.01$, *** $p<0.001$. <u>Abbreviations</u> (not including individual gene symbols): AML = acute myeloid leukemia, araC = cytarabine, CD = cluster of differentiation, DCs = dendritic cells, IPA = invasive pulmonary aspergillosis, NK = natural killer (cells).
